# Genomically localized disruption of gene expression underlies developmental meltdown in the *Triturus* balanced lethal system

**DOI:** 10.64898/2026.12.10.772933

**Authors:** Olga Paulouskaya, Wiesław Babik, Manon C. de Visser, Michael Fahrbach, Marijan Višić, Ben Wielstra

## Abstract

**Background:** In a balanced lethal system, a chromosome occurs in two distinct forms, A and B, each lacking a different set of essential genes. Consequently, only AB individuals are viable, whereas AA and BB embryos die, resulting in the loss of half of the reproductive output under Mendelian inheritance. The best-known balanced lethal system affects crested and marbled newts (the genus *Triturus*), in which developmental arrest occurs halfway through embryogenesis. We test the hypothesis that lethality is caused by the absence of a particular A-linked gene (missing from B) or B-linked gene (missing from A) whose function first becomes essential at the stage of developmental arrest.

**Results:** We compare gene expression in ‘diseased’ AA and BB embryos as well as ‘healthy’ AB embryos, sampled at this stage, across ten *Triturus* species, and determine the genomic locations of differentially expressed genes. Across the genus *Triturus*, hundreds of genes are consistently underexpressed in AA or BB embryos. The strongest expression differences overwhelmingly involve A-linked or B-linked genes. Many of these A- and B-linked genes appear to have essential functions, with knockout of their orthologs resulting in lethality in mice, about a third during embryonic or prenatal development.

**Conclusions:** No single A- or B-linked gene emerges as obviously responsible for developmental arrest in BB or AA embryos. Instead, we propose that developmental meltdown results from the exhaustion of maternally supplied gene products encoded by multiple such genes – products that cannot be replenished from the zygotic genome. Remarkably, maternal gene products may sustain embryonic development until as late as the tailbud stage.

## Background

Balanced lethal systems are among the most severe naturally occurring genetic disorders [1, 2]. A particular chromosome occurs in a diploid species in two distinct forms, which we call A and B. A and B each lack a different set of indispensable genes. As a consequence, only individuals that possess both A and B are viable. Individuals that inherit either A or B from both their parents die. Therefore, in accordance with the rules of Mendelian inheritance, lethality occurs at the remarkably high frequency of 0.5 (Fig. 1).

**Fig. 1.**
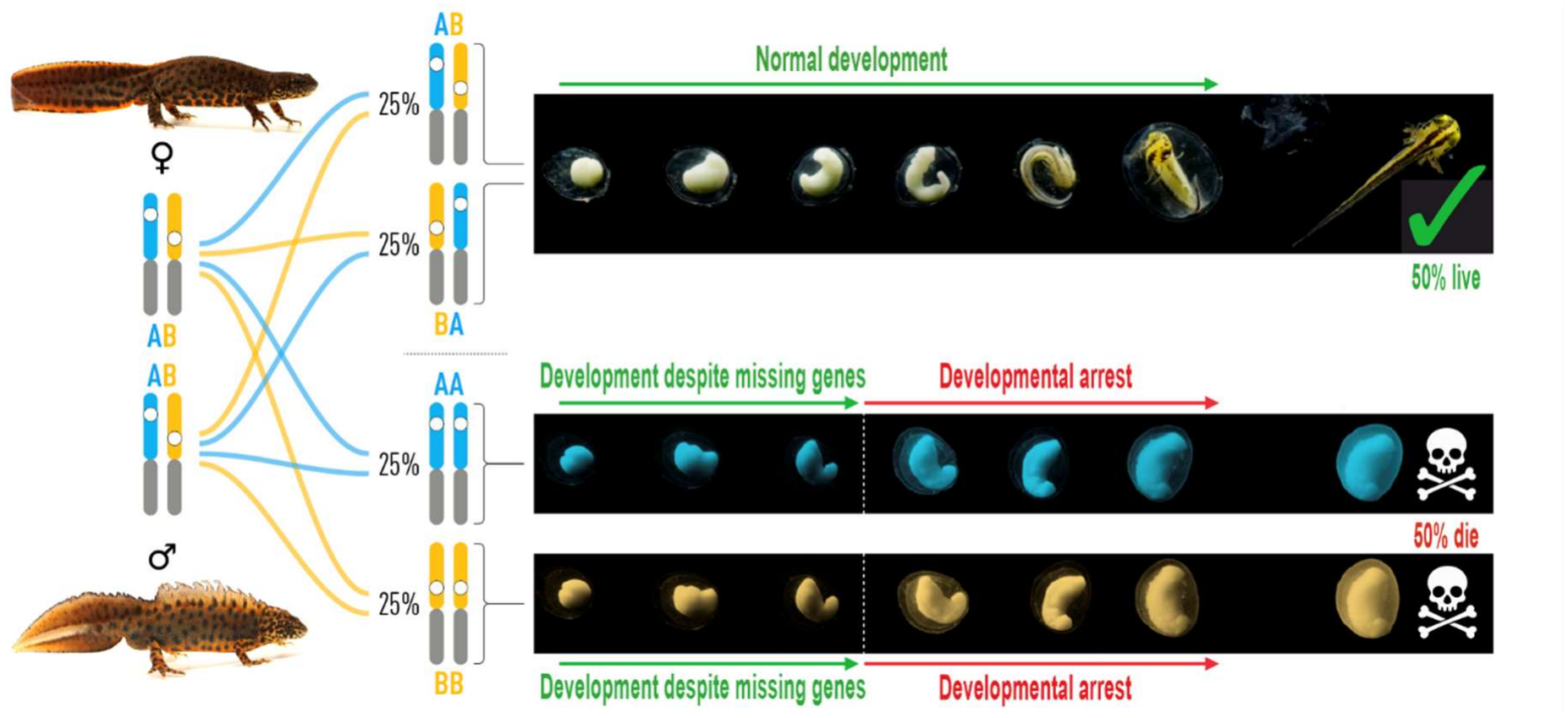
A balanced lethal system cuts reproductive output in half. In some diploid organisms, most notably *Triturus* newts, adults possess two forms of a particular chromosome: A and B. Chromosome form A compensates for genes missing from chromosome form B and *vice versa* (open circles). Because gametes randomly inherit A or B, upon fertilization, the diploid zygotes can end up with one of four chromosome combinations. Half the offspring are heterozygous (AB = BA) and possess all genes; these individuals are viable. The other half are homozygous (AA or BB) and lack certain genes; these individuals die. In *Triturus*, AA and BB embryos undergo developmental arrest roughly halfway through embryonic development – half the eggs of *Triturus* newts do not hatch.

Balanced lethal systems pose an evolutionary paradox because, despite the obligatory loss of half of the reproductive output, they have evolved repeatedly across the tree of life [2, 3]. The best-known example concerns the newt genus *Triturus*, which comprises the crested and marbled newts [4]. Whereas *Triturus* embryos of the AB genotype are ‘healthy’, ‘diseased’ AA and BB embryos experience developmental arrest and eventually die roughly halfway through embryogenesis, during the tailbud stage [5, 6]. The considerable resources invested are simply lost; diseased eggs are not resorbed by the mother or eaten by healthy siblings [7].

Cytogenetic studies show that chromosome 1 drives the *Triturus* balanced lethal system. The A and B forms of this chromosome are characterized by a non-recombining long arm [6, 8, 9]. The underlying genomic architecture has recently been described and involves a reciprocal exchange between homologues of chromosome 1 in the *Triturus* ancestor. This exchange resulted in one set of over a hundred genes being deleted from A and duplicated on B, and another set of over a hundred genes being deleted from B and duplicated on A [10, 11]. A major question remains: which of the many genes missing from A or B are responsible for death in the balanced lethal system?

Here, we analyze gene expression in embryos of all three genotypes, collected at the critical developmental stage, for ten *Triturus* species. We conduct differential gene expression analysis to establish which genes are underexpressed in diseased AA or BB embryos, map their genomic positions, and assess their functional importance. Our hypothesis is that diseased embryos die because they lack a particular A- or B-linked gene whose function first becomes essential at the critical developmental stage. We predict that such genes 1) are consistently A- or B-linked across the genus *Triturus* and 2) fulfill a crucial function during embryogenesis.

## Results

### Transcriptome assembly and orthogroup identification

We performed mRNA sequencing and obtained ∼20 million paired-end reads per embryo (Supplementary Table S1 in Additional file 1). On average, 200 million reads per species were used for *de novo* transcriptome assembly with Trinity. This yielded ∼350,000 Trinity transcripts per species (Supplementary Table S2). Trinity groups these transcripts into ‘Trinity genes’. Clustering transcripts within Trinity genes using CD-HIT reduced each transcriptome to approximately 80,000 representative sequences. Proteins predicted from the *Triturus* representative sequences, together with the longest predicted protein for each sharp-ribbed newt (*Pleurodeles waltl*) gene, were used to infer orthogroups with OrthoFinder. Orthogroups represent families of sequences derived from a single gene in the last common ancestor of *Triturus* and *Pleurodeles*. We identified 10,934 orthogroups containing sequences from all ten *Triturus* species, of which 9,006 (82.4%) also contained *P. waltl* sequences.

### Differential gene expression

Differential gene expression between genotypes was tested for orthogroups occurring in all ten *Triturus* species while controlling for species effects (by fitting the model expr ∼ species + genotype in limma). We identified 901 orthogroups with at least a 1.5-fold expression difference between AA and BB at a false discovery rate of 0.05 (Fig. 2; Supplementary Table S3). Of these, 629 (69.8%) had higher expression in AA (hereafter referred to as A orthogroups) and 272 (30.2%) had higher expression in BB (B orthogroups). As predicted, A orthogroups generally showed higher expression in AB than in BB, whereas B orthogroups generally showed higher expression in AB than in AA (Fig. 2). Expression profiles of the top 50 A and top 50 B orthogroups showed that the expression differences between AA and BB were not only highly significant, but also highly conserved across *Triturus* species (Supplementary Fig. S1 in Additional file 2). This is consistent with the observation that the timing of developmental arrest is highly conserved across *Triturus* species for both AA and BB embryos, occurring during the tailbud stage [9].

**Fig. 2.**
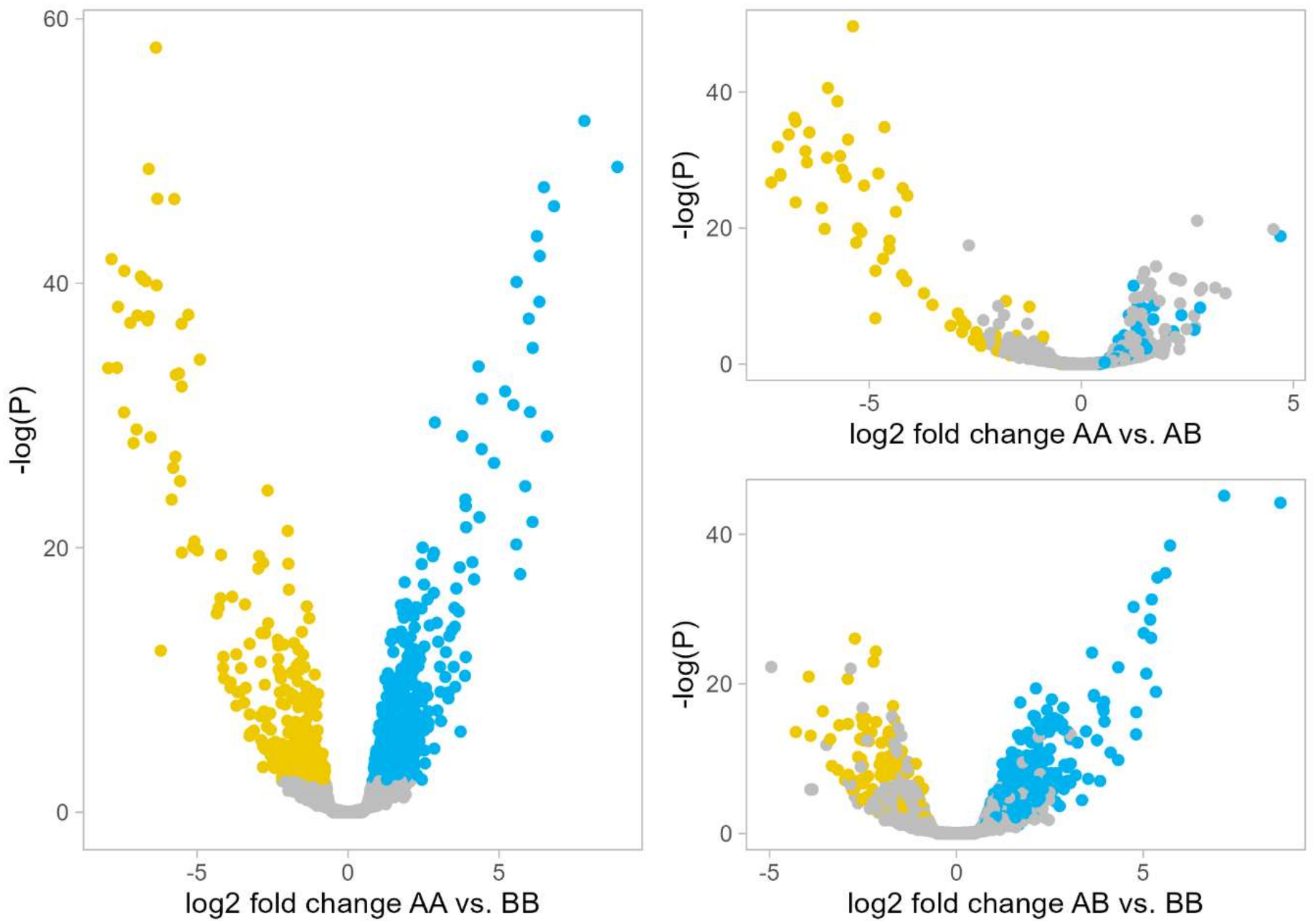
Differential gene expression between genotypes in the *Triturus* balanced lethal system. Gene expression is compared between diseased AA embryos (lacking the B form of chromosome 1) and BB embryos (lacking the A form) and the two are compared to healthy AB embryos (possessing both forms). Colors indicate genes (orthogroups) significantly overexpressed in AA compared to BB (blue) or in BB compared to AA (orange).

### Genomic localization

Most of the A and B orthogroups (722/901, 80.1%) could be unambiguously mapped to the *P. waltl* genome [12]. The existing *T. cristatus* reference genome [13] was not suitable for this purpose because most orthogroups unique to chromosome form B (see below) are missing from the chromosome-scale primary assembly and are instead found in contigs of the fragmented alternate assembly (Supplementary Analysis S1; Supplementary Fig. S2). Both A and B orthogroups were highly overrepresented (randomization test, both P < 10^-5^) in the 42–454 Mb region of *Pleurodeles* chromosome 6, syntenic to the polymorphic region of chromosome 1 in *Triturus* that is involved in the balanced lethal system [10, 11]. Within this region, A orthogroups predominantly (39 out of 42) occupied the 228–454 Mb interval, whereas B orthogroups were concentrated almost exclusively (42 out of 43) in the adjacent 42–214 Mb interval (Fig. 3; Supplementary Table S3). The four remaining orthogroups mapped to portions of Pleurodeles chromosome 6 where genes previously identified as unique to either chromosome form A or B are interspersed [10]. Hereafter, we refer to the 81 genes showing concordance between genomic location and genotype-specific expression as A-linked and B-linked genes. The genomic clustering is even more pronounced among the most strongly differentially expressed orthogroups: 94% of the top 50 mapped to the *Pleurodeles* chromosome 6 region syntenic to the polymorphic region of chromosome 1 in *Triturus*. Thus, despite hundreds of differentially expressed orthogroups across the transcriptome, the overwhelming majority of the strongest expression differences involve orthogroups located within the polymorphic region of chromosome 1.

**Fig. 3.**
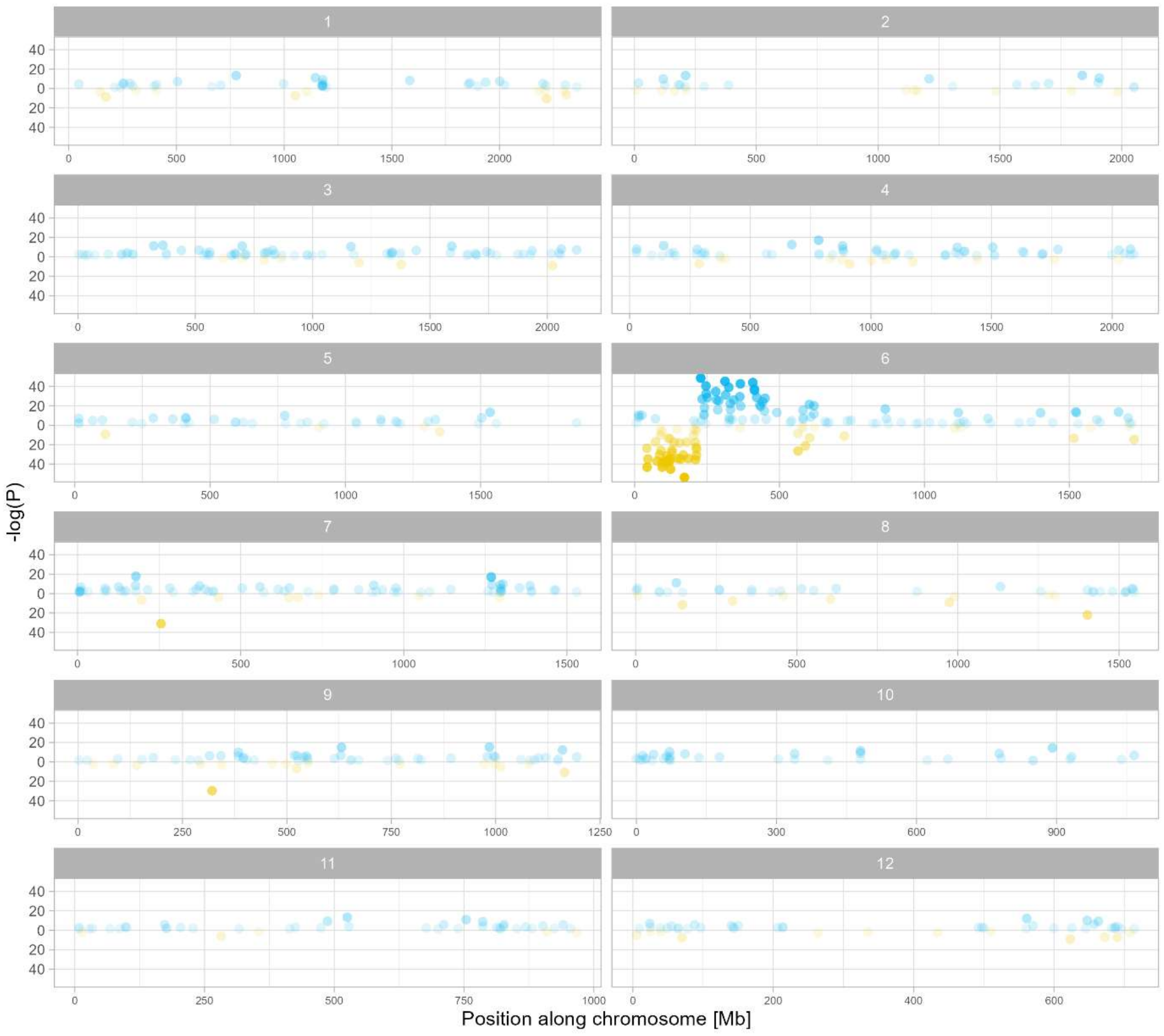
Genomic distribution of differentially expressed genes in the *Triturus* balanced lethal system. Shown are the genomic positions of genes (orthogroups) differentially expressed between AA and BB *Triturus* embryos on the chromosome-level genome assembly of *Pleurodeles waltl* (numbers above panels indicate the 12 chromosomes). Colors indicate genes significantly overexpressed in AA compared to BB (blue, above the baseline) or in BB compared to AA (orange, below the baseline). Color intensity corresponds to statistical support, represented by −log(P) on the y axis. The vast majority of the most strongly differentially expressed genes are located on chromosome 6 of *P. waltl*, in the region syntenic to the polymorphic region of *Triturus* chromosome 1 that is involved in the balanced lethal system.

### Functional characterization

Orthogroups underexpressed in AA or BB embryos fulfill diverse biological functions. Gene Ontology enrichment analysis indicates that A orthogroups are enriched for functions related to genome maintenance, DNA replication and repair, transcriptional regulation, mitochondrial function and protein homeostasis, whereas B orthogroups are enriched for developmental processes, gene expression regulation and signaling pathways (Supplementary Table S4). To further assess the functional importance of A- and B-linked genes, we matched their assigned mouse genes to phenotypic data from the International Mouse Phenotyping Consortium. Of the 901 orthogroups, 624 were assigned to mouse genes, of which 621 assignments could be resolved to 605 distinct mouse genes, including assignments for 73 of the 81 A- and B-linked genes (Supplementary Table S3).

In total, 125 orthogroups were associated with lethality following knockout of their inferred mouse orthologs, including 22 A- and B-linked genes (13 A-linked and 9 B-linked), 8 of which (5 A-linked and 3 B-linked) were embryonic or prenatal lethal. For at least seven of these genes (five A-linked and two B-linked), lethality was reported prior to organogenesis (Table 1). These genes fulfill diverse and fundamental cellular functions, including membrane trafficking, RNA export, chromatin remodeling, protein prenylation and transcriptional regulation (Supplementary Table S5). An additional 150 orthogroups were classified as viable with abnormal phenotypes, including 15 A- and B-linked genes (7 A-linked and 8 B-linked). For only two A- and B-linked genes was knockout documented to result in viable mice without detected abnormal phenotypes, whereas for two genes abnormal phenotypes were detected but viability was unknown. For 32 genes with an assigned mouse ortholog, no knockout phenotype data were available, and for eight genes no mouse ortholog was identified in our analysis (Table 1). Thus, many A- and B-linked genes are associated with lethality or abnormal phenotypes following knockout, indicating their functional importance.

**Table 1.** Mouse knockout phenotypes of inferred orthologs of A- and B-linked genes in *Triturus*.

| **Mouse knockout phenotype** | **A-linked** | **B-linked** | **Total** |
|---|---|---|---|
| Lethal prior to organogenesis | 5 | 2 | 7 |
| Other embryonic/prenatal lethal | 0 | 1 | 1 |
| Preweaning lethal, timing unspecified | 8 | 6 | 14 |
| Viable with abnormal phenotype | 7 | 8 | 15 |
| Abnormal phenotype, viability unknown | 1 | 1 | 2 |
| Viable without detected abnormal phenotype | 1 | 1 | 2 |
| Mouse gene identified, knockout phenotype data unavailable | 14 | 18 | 32 |
| No mouse gene identified | 3 | 5 | 8 |
| Total | 39 | 42 | 81 |

## Discussion

### The most strongly underexpressed genes in diseased Triturus embryos are absent from the genome

A large number of genes is markedly underexpressed in diseased AA or BB *Triturus* embryos (Fig. 2). We asked whether these underexpressed genes are located on either the A or B form of chromosome 1. The available *Triturus* genome assembly [13] could not be used for this purpose because it does not provide chromosome-scale assemblies of both the A and B forms of chromosome 1 – presumably due to the complicated genomic architecture involved (Supplementary Fig. S2). Rather, given the high degree of synteny between newt genomes [11], we mapped the underexpressed genes to the chromosome-level genome assembly of the sharp-ribbed newt (*P. waltl*) [12] (Fig. 3).

The vast majority of the genes showing the strongest underexpression in either AA or BB *Triturus* embryos are located within two adjacent intervals on *Pleurodeles* chromosome 6, syntenic with the polymorphic region of *Triturus* chromosome 1 [10, 11]. We consider genes within these intervals that show the corresponding genotype-specific underexpression to be A-linked or B-linked, i.e., physically absent from the genomes of BB or AA embryos, respectively. Expression differences of the remaining genes, most of which are presumably present in the genomes of all embryos, are less pronounced and these genes are scattered across the *Pleurodeles* genome. Such expression differences could represent artifacts of the transcriptomic analysis or secondary transcriptional responses to the absence of A- or B-linked genes.

### No single A- or B-linked gene emerges as the obvious cause of lethality

How essential are the genes that are absent from the genome of diseased AA and BB *Triturus* embryos? Gene loss frequently has severe developmental consequences: estimates in mice suggest that approximately a quarter of gene knockouts result in embryonic lethality [14]. Indeed, knockout of the mouse orthologs of many genes that are A- and B-linked in *Triturus* results in lethality, in about a third of cases during embryonic or prenatal development [15]. Because phenotypic data are unavailable for approximately half of the A- and B-linked genes, additional genes are likely to be associated with lethality.

Given the number and functional diversity of the genes associated with lethality, no single A-linked or B-linked gene emerges as obviously responsible for developmental arrest in BB or AA embryos, respectively. Although we cannot rule out our initial hypothesis that lethality in each genotype is caused by the absence of a particular gene whose function first becomes essential at the critical developmental stage, we consider it more plausible that lethality is the consequence of widespread loss of essential gene functions.

### How can diseased embryos survive until the tailbud stage?

It is striking that diseased AA and BB *Triturus* embryos survive as long as they do [5, 16]. Whereas knockout of several individual A- or B-linked gene orthologs in mice results in lethality prior to organogenesis, diseased AA and BB embryos manage to develop until roughly halfway through normal embryogenesis (up to c. 7 out of 16 days at 19°C) [9, 16], despite simultaneously lacking an entire set of essential genes. Remarkably, embryos of both genotypes arrest at roughly the same developmental stage, the tailbud stage [9] – even though they lack completely different sets of essential genes.

The tailbud stage falls within the so-called ‘phylotypic period’, a phase of embryonic development during which all members of a phylum tend to show a particularly high evolutionary conservation in morphology and gene expression [17–22]. In contrast, before and after the phylotypic period, embryos are relatively disparate. This temporary conservation over the course of embryonic development is known as the ‘hourglass model’ [23, 24]. During the phylotypic period, intricate developmental processes take place, such as the regulation of anterior-posterior body axis formation by the Hox genes [18] and highly interdependent molecular signaling among developmental modules [23]. The exceptional evolutionary constraint observed is thought to signify a particularly small margin for error in the execution of fundamental developmental programs during the phylotypic period [24] – everything has to be just right. From this perspective, it is perhaps not surprising that lethality in the *Triturus* balanced lethal system becomes manifest during the phylotypic period. However, this explanation does not account for why embryos remain viable for roughly half of embryogenesis, despite missing many genes with essential functions.

We propose that the delayed onset of developmental arrest and eventual death in the balanced lethal system reflects a particularly long reach of maternal developmental control in *Triturus*, with maternally supplied gene products only becoming exhausted at the tailbud stage. Although the exact timing of the maternal-to-zygotic transition – when maternally supplied mRNAs are progressively degraded and zygotic transcription takes over – differs between taxa, extensive degradation of maternally supplied mRNAs generally occurs well before the tailbud stage [25–27]. Maternal proteins generally persist longer than maternal mRNAs and vary considerably in their degradation dynamics, but sustaining the functions of many missing essential genes until the tailbud stage would require an exceptionally prolonged and extensive maternal contribution [28–30]. Translation from maternally supplied mRNAs could further extend the maternal contribution into embryogenesis, but these proteins would eventually become depleted because the genes encoding them are absent from the zygotic genome.

## Conclusions

Our comparative transcriptomic analysis reveals that the strongest gene expression differences between diseased AA and BB embryos across the genus *Triturus* involve genes located within the polymorphic region of chromosome 1, many of which fulfill essential functions. The *Triturus* balanced lethal system constitutes a remarkable natural experiment, persisting for approximately 25 million years, that reveals the robustness of vertebrate embryogenesis to widespread loss of essential zygotic gene functions. Testing whether this developmental robustness reflects an exceptionally prolonged maternal contribution will require profiling both transcript and protein abundance throughout *Triturus* embryogenesis [31].

## Methods

### Embryo sampling

*Triturus* embryos were obtained by M.F. from his personal breeding colony in 2020 (Supplementary Table S1). We harvested *Triturus* embryos during the tailbud stage (c. stages 23-25 in the *Triturus* staging table of embryonic development [16]), the period when AA and BB embryos experience developmental arrest [5, 6], for ten *Triturus* species. We included both the Balkan and Italian lineages of *T. carnifex*, which likely represent distinct species [32], but not *T. rudolfi*, closely related to *T. pygmaeus*, which was only described after our sampling [33]. For each species, three biological replicates per genotype were included (3 AA, 3 BB and 3 AB). Embryos were randomly sampled without regard to sex, which was not determined. Embryos were sacrificed and preserved by direct immersion in ethanol, without prior anaesthesia.

### RNA extraction and mRNA sequencing

DNA and RNA were co-extracted from whole embryos with Qiagen’s AllPrep DNA/RNA Mini Kit. Because embryo genotypes were unknown beforehand, we extracted DNA and RNA from more embryos than ultimately required. We genotyped these embryos using a multiplex PCR approach [34] to determine whether they were AB, AA or BB. Three individuals per genotype per species were selected for mRNA sequencing, resulting in a total of 90 embryos. Library preparation, including poly(A) enrichment, and Illumina NovaSeq (2 × 150 bp) sequencing were performed by Novogene.

### Read preprocessing

Adapters were removed from the raw sequencing reads using TrimGalore v0.6.10 [35]. Read pairs in which one or both reads were shorter than 36 bp after trimming were discarded. To remove ribosomal RNA reads, the remaining reads were mapped to the SILVA Parc database 138.1 [36] using Bowtie2 v2.4.5 [37] with the --very-sensitive-local parameter. Read pairs that did not map to either the small or large ribosomal subunit databases were retained for downstream analyses.

### De novo transcriptome assembly

We used Trinity v2.15.1 [38] with default parameters to perform *de novo* transcriptome assembly for each *Triturus* species. For each assembly, we combined the reads from all genotypes and biological replicates (3 AA, 3 BB and 3 AB; 9 individuals in total per species). *De novo* transcriptome assemblies contain multiple reconstructed transcripts that may be isoforms derived from a single gene. Trinity attempts to group such transcripts into ‘genes’. To reduce redundancy within each transcriptome, we first used TransDecoder v5.5.0 [39] to predict candidate coding transcripts. Next, transcript sequences were clustered using CD-HIT-EST v4.8.1 [40], and the longest sequence from each cluster was retained for downstream analyses. Transcript abundance was quantified for each biological replicate using Salmon v1.9.0 [41] within the Trinity suite. Abundance was estimated at the level of Trinity “genes”, resulting in a separate abundance table for each species. As our goal was to perform a comparative analysis of gene expression across species, we needed to match genes across species by assigning them to orthogroups.

### Orthogroup identification

To identify orthologs across *Triturus* species and link them, where possible, to genes with known genomic positions in the *Pleurodeles waltl* genome, we used OrthoFinder3 [42]. Proteins predicted from the CD-HIT sequences of all *Triturus* species, the longest protein per *P. waltl* gene (reference genome GCF_031143425.1; [12]), and the *Triturus* species tree [43] were used to identify orthogroups. Orthogroups were annotated with gene symbols and Gene Ontology terms using eggNOG-mapper v2 [44], using the longest protein from each orthogroup.

### Differential gene expression analysis and genomic localization

The original transcript abundance tables and orthogroup assignments were used to produce orthogroup-based transcript abundance tables for all species, retaining only orthogroups present in all *Triturus* species. In some cases, CD-HIT sequences from a single Trinity ‘gene’ were assigned to more than one orthogroup; such sequences were excluded from the analysis. Our main goal was to identify orthogroups that differed in expression between AA and BB. We also predicted that orthogroups with lower expression in either AA or BB would have higher expression in AB.

As the genomic basis of the balanced lethal system appears the same across the entire genus [10], we were interested in identifying orthogroups showing genotype-dependent expression differences that were consistent across species. We used limma’s voom() function [45] to fit the model expr ∼ species + genotype, with appropriate contrasts defined for all three genotype pairs. This model tests the effect of genotype on the expression level, while controlling for differences in mean expression between species; both species and genotype were treated as fixed effects. Because a large number of orthogroups showed significant differential expression between AA and BB genotypes, we used the treat() function to focus on those with the strongest effects and identify orthogroups exhibiting at least 1.5-fold expression differences.

The genomic positions of orthogroups differentially expressed between AA and BB that could be unambiguously linked to a single *P. waltl* gene were visualized to assess whether they clustered within the region of *P. waltl* chromosome 6 syntenic to the long arm of *Triturus* chromosome 1 [10, 11]. Significance of clustering within this region was tested by randomly permuting the “A”, “B”, and “not differentially expressed” orthogroup labels among mapped orthogroups 100,000 times and comparing the observed numbers of A and B orthogroups with their respective permutation distributions.

### Functional enrichment analysis

We tested whether Gene Ontology biological process, molecular function, or cellular component categories were overrepresented among A and B orthogroups. Tests were performed using the R package topGO v2.64.0, applying Fisher’s exact test and the “weight01” algorithm [46] to deal with the Gene Ontology graph structure; only Gene Ontology categories with at least 10 members among the A or B orthogroups were considered.

### Gene annotation and knockout phenotype analysis

The eggNOG “Preferred_name” assigned to each orthogroup was mapped to an official *Mus musculus* gene symbol using the UniProt ID Mapping service [47], restricting mappings to reviewed mouse (Swiss-Prot) entries. Unresolved mappings were subsequently inspected and mouse gene symbols were assigned where an unambiguous match could be established. Mouse gene assignments were checked against NCBI Gene [48], UniProt [47] and Mouse Genome Informatics (MGI) [49] records and standardized using MGI marker identifiers. These assignments represent inferred orthology rather than sequence-validated orthology. Provisional alternative gene assignments were not used for phenotype classification.

We used archived viability, gene-level phenotype and genotype–phenotype association data from the International Mouse Phenotyping Consortium [15] to determine whether knockout of the corresponding mouse gene results in lethality or other phenotypic abnormalities. Lethality was classified according to the earliest documented developmental stage based on homozygous or hemizygous knockout phenotypes, distinguishing lethality prior to organogenesis, other embryonic or prenatal lethality, and preweaning lethality with developmental timing unspecified. Knockouts scored as lethal or subviable in the viability assessment were classified as preweaning lethal in the absence of more specific developmental timing information. Classification as viable with abnormal phenotypes required documented viability and evidence of phenotypic abnormalities. Classification as viable without detected abnormal phenotypes required documented viability, zero reported phenotype hits and no evidence to the contrary. Cases with mixed viability or lethality evidence were classified separately, as were cases with unavailable viability or phenotype data or unresolved mouse gene assignments. Phenotype classifications were summarized per orthogroup rather than per unique mouse gene. For the A- and B-linked genes, we additionally compiled functional descriptions of the corresponding reference genes based on NCBI Gene and UniProt records.

### Use of generative AI

During the preparation of this manuscript, the authors used ChatGPT (OpenAI) to assist with language editing and improving clarity and readability, as well as with database queries and the development of scripts for functional annotation and mouse knockout phenotype analysis. The authors reviewed the analyses and edited the resulting text and take full responsibility for the content of the manuscript.

## Declarations

### Ethics approval and consent to participate

The owner of the breeding colony (co-author M.F.) provided informed consent for the use of the embryos in this study. Housing and breeding salamanders as a private individual does not require a license (BGBl. I S. 3125, 3126, 3750). Housing and breeding protocols complied with EU directive standards (EU directive annex III, section B, Table 9.1) and were reviewed by the Animal Welfare Body Leiden. As per EU legislation regarding the protection of animals used for scientific purposes (EU Directive 2010/63/EU, Article 1(3)(a)(i)), sacrificing embryos that are not yet feeding independently falls outside the scope of this directive. Therefore, formal ethical approval for embryo sampling was not required.

### Consent for publication

Not applicable.

### Availability of data and materials

Raw sequencing data are deposited at NCBI SRA under BioProject ID PRJNA1230135 [50]. Additional processed data and analysis files are available on Zenodo [51].

### Competing interests

The authors declare no competing interests.

### Funding

Funding was provided by the European Research Council (ERC) under the European Union’s Horizon 2020 research and innovation programme (Grant Agreement No. 802759). The funding body had no role in the design of the study, collection, analysis and interpretation of data, or writing of the manuscript.

### Authors’ contributions

O.P.: Formal analysis. W.B.: Conceptualization, Formal analysis, Writing – review & editing. M.C.d.V.: Resources. M.F.: Resources. M.V.: Formal analysis. B.W.: Conceptualization, Supervision, Funding acquisition, Writing – original draft. All authors commented on the manuscript and read and approved the final version.

## Acknowledgements

Jessica Kamphorst helped in the lab. Michael Richardson commented on an earlier draft. This work was performed using the compute resources from the Academic Leiden Interdisciplinary Cluster Environment (ALICE) provided by Leiden University.

## Additional files

**Additional file 1 (XLSX).** Supplementary Tables S1–S5, including sample details, transcriptome assembly statistics, differential gene expression results, Gene Ontology enrichment analysis and functional characterization of A- and B-linked genes.

**Additional file 2 (DOCX).** Supplementary Analysis S1 and Supplementary Figures S1–S2, including accompanying captions.

## Notes

### Competing Interest Statement

The authors have declared no competing interest.

