## Additional File 2 for "Genomically localized disruption of gene expression underlies developmental meltdown in the *Triturus* balanced lethal system"

### Supplementary Analysis S1. Mapping differentially expressed orthogroups to the *Triturus* genome.

To determine the locations of the 85 differentially expressed orthogroups mapping to the 42–454 Mb interval of *Pleurodeles waltl* chromosome 6 in the *Triturus cristatus* genome assembly (NCBI accessions GCA_964204655.1 for the primary and GCA_964204665.1 for the alternate assembly; [1]), we used the following procedure. First, we mapped all *T. cristatus* sequences from each A or B orthogroup to both assemblies using Minimap2 v2.30 [2]. To assess whether a given A or B orthogroup mapped substantially better to one assembly than to the other, we calculated the ratio between the longest match in the less strongly supported assembly and the longest match in the better-supported assembly. We considered a ratio of ≤0.8 to indicate substantially better mapping; otherwise, the orthogroup was classified as mapping similarly well to both assemblies. For A and B orthogroups assigned to a single assembly, we plotted their positions relative to their positions on *Pleurodeles waltl* chromosome 6 [3], by choosing the position of the longest match in each A or B orthogroup.

Of the 85 A and B orthogroups, 83 (97.6%) mapped to the *T. cristatus* genome. Of these, 36 mapped to both the primary and alternate assemblies, 28 only to the primary assembly, and 19 only to the alternate assembly. Overall, 72 of the 83 A and B orthogroups (86.7%) mapped substantially better to one assembly: 40 to the primary assembly and 32 to the alternate assembly. Among the orthogroups that mapped better to the primary assembly, 33 (82.5%) were located on chromosome 1_1. All of these were A orthogroups (Supplementary Fig. S2). All orthogroups that mapped better to the alternate assembly contigs were B orthogroups (Supplementary Fig. S2). Because A and B orthogroups preferentially map to the primary and alternate assemblies, respectively, the available *T. cristatus* genome assembly is unsuitable for assessing the relative locations of A- and B-linked genes. It is also noteworthy that the genes corresponding to the A orthogroups appear to occur in a similar order as in the *P. waltl* genome, although the corresponding genomic region appears to be greatly expanded in *T. cristatus*.

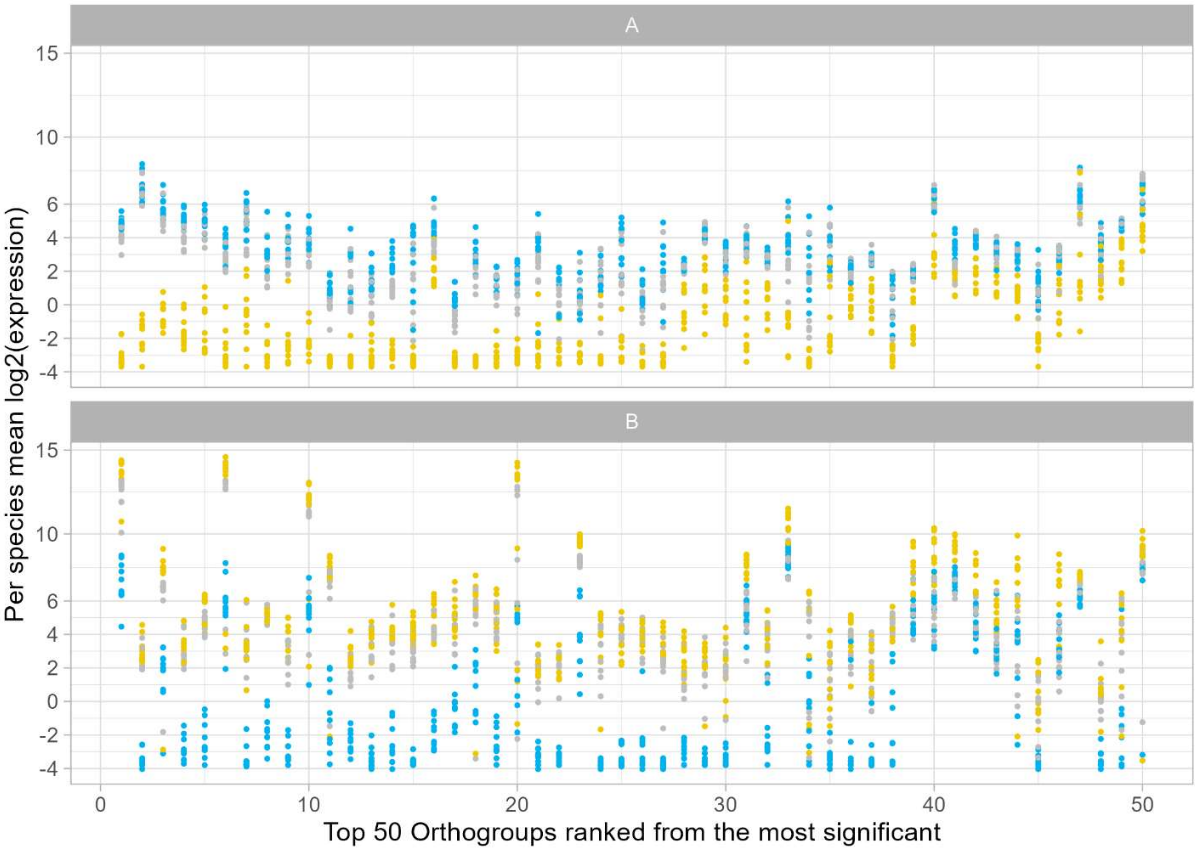


**Fig. S1. Expression of the top 50 A and top 50 B orthogroups across *Triturus* species, ranked by significance.** The two panels show mean log2 expression values for each species and genotype for the 50 A orthogroups most significantly overexpressed in AA relative to BB (upper panel) and the 50 B orthogroups most significantly overexpressed in BB relative to AA (lower panel). Diseased AA embryos are shown in blue, diseased BB embryos in orange, and healthy AB embryos in grey.

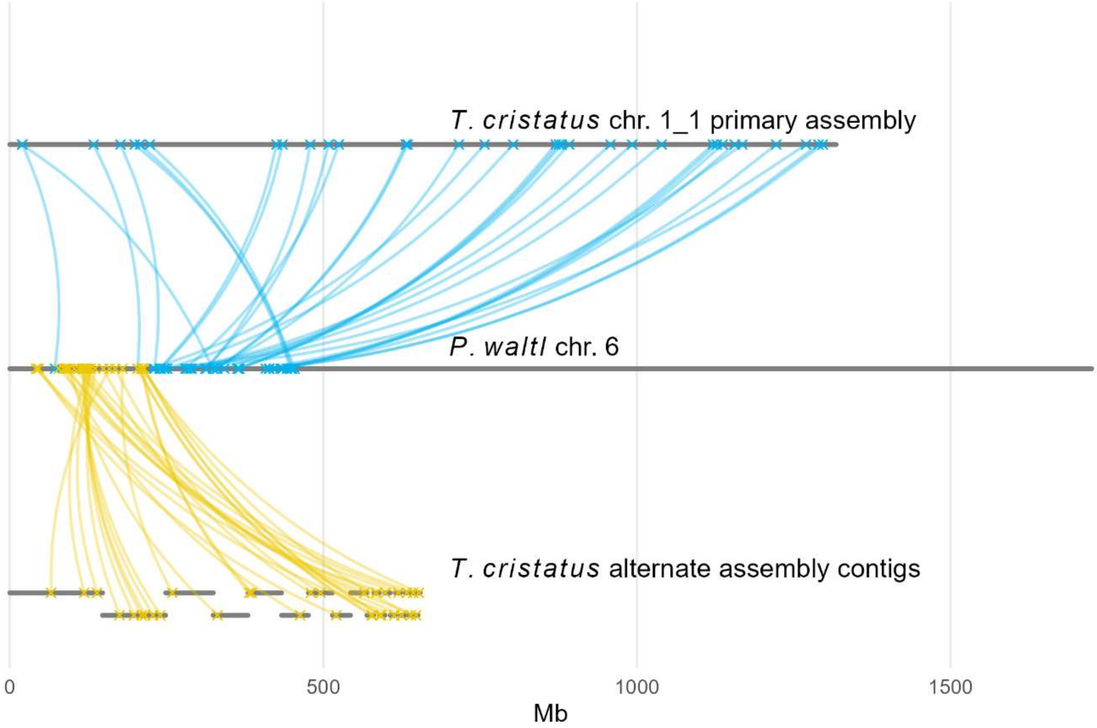


**Fig. S2. The position of A and B orthogroups in the genome assembly of the crested newt *Triturus cristatus*.** A orthogroups (blue) map to chromosome 1_1 in the primary *T. cristatus* assembly and B orthogroups (orange) map to multiple contigs in the alternate assembly. Contigs in the alternate assembly are ordered by length. The position of A and B orthogroups in the *T. cristatus* assembly is shown relative to their positions on *Pleurodeles waltl* chromosome 6.
